# Impact of Nanoscale Mechanics of Liquid-Liquid Interfaces on the Forward Programming of Induced Pluripotent Stem Cells

**DOI:** 10.64898/2026.12.03.771012

**Authors:** Daniel Hayler, Johnson Lee, Davide Danovi, Julien E. Gautrot

## Abstract

Induced pluripotent stem cells (iPSCs) have rapidly transformed the fields of regenerative medicine and advanced in vitro models, allowing the derivation of a broad range of cells and organoids whilst preserving the genetic background of patient cells. Whilst differentiation of iPSCs is typically associated with long protocols and relatively low yields, direct reprogramming induced through the expression of transcription factors and master regulators of differentiation into defined lineages such as skeletal myocytes and glutamatergic neurons has recently been proposed, with particularly high success rates. The scale up of production of associated cells requires the control of direct reprogramming on defined microcarriers. For such applications, microdroplets recently attracted attention owing to their simple formulation and processing of resulting cell cultures and microtissues, for example for the expansion of iPSCs and differentiation into cardiomyocytes. However, the impact of the cell microenvironment and microcarrier formulation on direct reprogramming has not yet been explored. In this report, we investigate the differentiation of iPSCs programmed to differentiate into skeletal myocytes and glutamatergic neurons at oil-water interfaces. We show that the selection of protein nanosheets with strong nanoscale mechanical properties enables the maintenance of programmed skeletal myocytes phenotypes at oil interfaces, to comparable levels to tissue culture plastic. We evidence that the toughness of protein nanosheets allows corresponding interfaces to resist fracture during myocyte contractility. In contrast, programmed glutamatergic neurons are found to spread and maintain comparable expression of β3-tubulin on the range of protein nanosheet-stabilised oil interfaces tested, in agreement with the weaker contractile behaviour of these cells. In turn, we demonstrate that the protein nanosheets identified to support directly reprogrammed skeletal myocytes and glutamatergic neurons enable their maintenance on microdroplets. Therefore, microdroplets displaying controlled nanoscale mechanics are promising candidates for the production of differentiated cells by cell programming from engineered iPSCs.

## 1. Introduction

The ability of induced pluripotent stem cells (iPSCs) to differentiate into a broad range of cell type presents significant opportunities for both research and therapeutic applications (Takahashi & Yamanaka, 2006). This offers unique opportunities, not only for tissue repair, to replenish a tissue mass post traumatic injury or in the context of ageing, but also for the correction of genetic diseases (Corti, et al., 2012; Huang, et al., 2015). The translation of some of these potential therapies is also making significant progress, with two iPSC-based therapies targeting heart failure and Parkinson diseases recently receiving approval in Japan (Mullard, 2026). However, the number cells often required for effective therapeutic dosing is estimated to require up to 10^9^ cells per treatment, depending on the disease target (Simaria, et al., 2014). Scalable approaches to culture iPSC-derived, mature cell types are required to meet this demand.

While differentiation of pluripotent stem cells can be achieved relatively easily using defined media to guide differentiation towards a specific lineage (Burridge, et al., 2014), this process can be time consuming (Tao & Zhang, 2016), often taking a matter of weeks and the resulting efficiency can vary greatly. To overcome these limitations, the introduction of exogenous genetic material encoding lineage-specific transcription factors into pluripotent stem cells to directly drive cell fate specification through forced expression of developmental master regulators (Zhang, et al., 2013; Pawlowski, et al., 2017).

Microcarriers are attractive for the scale up of iPSC culture and manufacturing as they provide a large surface area for attachment and expansion, a large surface area to volume ratio and the ability to be used in automated culture platforms such as bioreactors. A broad range of microcarriers types have been designed and investigated, including based on synthetic materials such as plastic (Lam, et al., 2015; Badenes, et al., 2016; Lam, et al., 2022; Knittel, et al., 2022; Vallabhaneni, et al., 2023) natural polymers such as alginate (Safonova, et al., 2021; Kwok, et al., 2022), collagen (Lin, et al., 2025), dextran (Silva, et al., 2015; Tzimorotas, et al., 2023) or gelatin (Kubis, et al., 2016; Yin, et al., 2024). Plastic microcarriers have been widely adopted for suspension cultures because they provide batch-to-batch consistency and mechanical robustness, making them more resistant to shear stress. However, their high stiffness is unphysiological and resulting cultures are difficult to process, for the separation of cell products. The possible contamination of cell products with microplastics is also a concern. To better recapitulate the mechanical properties of cell microenvironments, hydrogel-based microcarriers have been developed, offering softer interfaces in the kilopascal range (Lin, et al., 2025). Although these natural-polymer microcarriers can achieve expansion levels comparable to 2D cultures (Kwok, et al., 2022), they are often susceptible to enzymatic degradation and their processing and separation from cell products can be even more difficult than with plastic microcarriers.

Protein-stabilised emulsions have recently emerged as an attractive alternative to solid and hydrogel microcarriers for the culture of adherent cells (Peng & Gautrot, 2021; Chrysanthou, et al., 2023; Mojares, et al., 2024). Indeed, cell adhesion at the surface of liquids and oil droplets was recently reported (Kong, et al., 2018; Kong, et al., 2018; Hanga, et al., 2021; Jia, et al., 2020). This phenomenon was showed to result from the self-assembly of proteins such as albumin, fibronectin and poly(L-lysine) at liquid-liquid interfaces, into nanosheets with 7-12 nm thicknesses and strong mechanical properties (Kong, et al., 2018; Kong, et al., 2018; Kong, et al., 2022; Chrysanthou, et al., 2023; Mojares, et al., 2024; Jia, et al., 2020). If these protein nanosheets also present integrin-binding ligands, such as fibronectin, vitronectin, collagen or RGD peptides, adherent cells were found to spread at corresponding liquid-liquid interfaces, form focal adhesions and assemble a mature actin cytoskeleton (Kong, et al., 2018; Kong, et al., 2018; Chrysanthou, et al., 2023). In turn, protein nanosheets conferring sufficient interfacial elasticity and toughness to liquid-liquid interfaces allowed the proliferation of stem cells at the surface of oil substrates (Kong, et al., 2022; Peng, et al., 2023).

In order to support cell adhesion and proliferation for 3D cultures, the design of protein nanosheets for microdroplet stabilisation was therefore proposed to required three key properties (Chrysanthou, et al., 2023): tensioactive, to rapidly assemble at the surface of droplets during their formation and stabilise them; scaffolding, to confer strong interfacial shear mechanics allowing interfaces to resist cell-generated forces; and bioactive, so that interfaces can mediate integrin ligation and associated spreading. The resulting bioemulsion have been shown to support the culture of mesenchymal stem cells (MSCs) long term, maintaining their retention of key stem cell markers and capacity to differentiate into multiple lineages with comparable efficacy to standard 2D plastics or solid microcarriers (Peng & Gautrot, 2021). A wider range of adherent cells were also found to adhere and expand at the surface of protein nanosheet-stabilised microdroplets (Chrysanthou, et al., 2023; Minami, et al., 2017; Jia, et al., 2020; Zhang, et al., 2026; Jia, et al., 2020; Ueki, et al., 2024), even based on a broader range of oils (Peng, et al., 2023). Recently, bioemulsions were also showed to support the growth and pluripotency of induced pluripotent stem cells (iPSCs), allowing their subsequent differentiation into cardiomyocytes without further processing or separation from microcarriers (Mojares, et al., 2024). In addition, bioemulsions were showed to not only support the growth of MSCs, but also induce secretory phenotypes and matrix remodelling enabling the formation of microenvironments enabling the maintenance of haematopoietic stem cells (HSCs) (Bosch-Fortea, et al., 2023). Finally, hydrogel-like microenvironments based on microdroplets were recently proposed for the mimicking of adipose tissues to study the adhesion and migration of ovarian cancer cells, modelling their implantation in the omentum, an adipose tissue in which primary tumours home in and develop in high grade serous ovarian cancer (Gonzalez-Molina, et al., 2024).

While it has been demonstrated that iPSCs can expand and differentiate at liquid-liquid interfaces, extending this approach to a broader range of mature cell types will require tailoring both interfacial mechanical properties and the interface functionalisation. For example, myocytes grow on substrates of varying stiffness, but their structural organisation is optimal when the bulk stiffness of substrates is close to the physiological modulus of native muscle tissue, near 12 kPa (Engler, et al., 2004; Körner, et al., 2021). This suggests that muscle cells develop best on interfaces that mimic their native mechanical environment (Engler, et al., 2004; Jiwlawat, et al., 2019). Similarly, neuronal cultures exhibit stiffness-specific migration and spreading, with differentiation potential diminished when the elastic modulus exceeds that of native tissue (Tanaka, et al., 2018). While mechanical properties are critical for cell growth and organisation, surface chemistry plays an equally important role in guiding cell behaviour. Many cell types require specific ligands for proper attachment, spreading, and maturation. This includes the controlled differentiation of stem cells such as mesenchymal stem cells, regulated by the combined biochemistry and mechanics of the microenvironment (Discher, et al., 2009; Engler, et al., 2006; Trappmann, et al., 2012). However, the extra cellular matrix and its mechanics contribute to the regulation and maintenance of cell phenotypes during forward programming has not been investigated to date. How such parameters can be harnessed to enable the adhesion of engineered iPSCs on bioemulsions, and the maturation of programmed cells remains unexplored.

In this report, we propose to apply bioemulsions for the maturation and maintenance of iPSC-derived directly reprogrammed myocytes and glutamatergic neurons. We investigate the adhesion and phenotype of the two selected programmed model cells at liquid-liquid interfaces first (pinned droplets presenting low surface curvature), comparing the performance of a range of protein nanosheets. We characterise changes in interfacial mechanics taking place upon functionalization of corresponding interfaces with Geltrex, a Matrigel analogue important to maintain programmed cells. Finally, we demonstrate the maintenance of phenotype of myocytes and glutamatergic neurons upon seeding on bioemulsion based on microdroplets stabilised with one of the protein nanosheets identified. Therefore, this study establishes protein nanosheet-stabilised bioemulsion as an attractive platform for broader iPSC-based technologies, not only supporting pluripotency phenotypes, but also the maintenance of differentiating cells.

## 2. Materials and Methods

### 2.1. Culture of reprogrammed skeletal myocytes on 2D TPS

Direct reprogramming of iPSCs was carried out as previously reported using the opti-ox^TM^ technology (Pawlowski, et al., 2017) and cryopreserved cells were obtained from bit.bio (ioSkeletal Myocytes) generated after induction with Doxycycline (Sigma, D9891). Prior to thawing and seeding, tissue culture plates were coated with Geltrex (ThermoFisher, A1413201) diluted 1:100 in chilled DMEM F12 (ThermoFisher, 31330038) at 37°C for 1 hour. Cells were thawed into pre-warmed basal skeletal myocyte medium (Supplementary Table S1), centrifuged and resuspended in Doxycycline and ROCKi supplemented complete skeletal muscle medium (Supplementary Table S3). Cells were seeded at a final density of 150,000 cells/cm^2^ and cultured in an incubator at 37℃, 5% CO_2_. Media was changed after 24 h for Doxycycline supplemented skeletal myocyte medium without ROCKi (Selleck Chem, S1049-SEL; Supplementary Table S3). After 72 h, the media were changed for complete skeletal myocyte medium without Doxycycline Supplementary Table S2). Subsequently media change occurred every 48 h.

### 2.2. Culture of reprogrammed glutamatergic neurons on 2D TPS

Direct reprogramming of iPSCs was carried out as previously reported (Pawlowski, et al., 2017) and cryopreserved cells were obtained from bit.bio (ioGlutamatergic Neurons) generated after induction with doxycycline. Prior to thawing and seeding, cell culture plates were first coated with 100 μg/mL poly-D-lysine (PDL) (Sigma, P6407) overnight at 37℃. The following day, the excess of PDL solution was removed before plates were coated with Geltrex diluted 1:100 in chilled DMEM F12 (final concentration 0.12 mg/mL) at 37°C for 1 h. Glutamatergic neurons were thawed and resuspended in complete glutamatergic neuron medium with Doxycycline (Supplementary Table S4 and S5) before seeding at a density of 30,000 cells/cm^2^. Cultures were maintained in an incubator at 37℃, 5% CO2. 48 h after seeding the medium was replaced with Doxycycline and DAPT supplemented glutamatergic neuron medium (Supplementary Table S5) for a further 48 h, after which the medium was replaced with complete glutamatergic neuron medium every 48 h.

### 2.3. Pinned droplet generation

Glass slides were treated with plasma for 5 min at 100 % power (Henniker Plasma HPT-200) before being placed in a vacuum chamber with trichloro(1H,1H,2H,2H-perfluorooctyl) silane (Sigma, 448931), diluted 1:100 in anhydrous toluene, for 1 h. The resulting fluorinated glass slides were then attached to sticky well ibidi chambers (Thistle Scientific, 80808). To generate pinned droplets, the ibidi chambers were first sterilised before being filled with sterile PBS, adjusted to pH of 10.5 for PLL interfaces. 6 μL of Novec oil (3M, B40045191) was spread on the surface of the glass. Half of the PBS per well was removed and replaced with a solution of the protein of interest at a concentration of 2 mg/mL, thus resulting in a final protein concentration of 1 mg/mL, and incubated for 1 h. For interfaces requiring functionalisation (e.g. β-lactoglobulin, BLG), wells were washed by removing 50% of the PBS and replacing with fresh PBS three times before a solution of 4 mg/mL sulfosuccinimidyl 4-(N-maleimidomethyl)cyclohexane-1-carboxylate (sulfo-SMCC) (ThermoFisher, 22122) was added to reach a final concentration of 2 mg/mL and incubated for 1 h. Finally, after washing each well as previously outlined, then three times with DMEM F12, Geltrex, diluted in DMEM F12 to a final concentration of 0.12 mg/mL, was added and allowed to incubate for at least 1 h. Excess Geltrex solution was then washed away and replaced with the appropriate media for cell seeding.

### 2.4. Culture of programmed cells on pinned droplets

Cell culture on pinned droplet followed a similar protocol to their culture 2D TPS. For skeletal myocytes, media were changed via replacing 50% of the well media with fresh media three times. For glutamatergic neurons media change required only a half media change, without repetition.

### 2.5. Emulsion generation

Emulsions were generated by adding Novec oil and a 1 mg/mL aqueous protein solution of either BLG or PLL (in which case the PBS pH was adjusted to 10.5) in a glass vial at a ratio of 1:2 and vortexing vigorously for 15 s before allowing the resulting emulsion to settle and incubate for 1 h. Activation with sulfo-SMCC and functionalisation with Geltrex were carried out in a similar manner as previously described in section 2.3.

### 2.6. Seeding of programmed cells on emulsions

Wells of a tissue culture plate were coated with Poly-L-Lysine-Poly-Ethylene Glycol (PLL-PEG) (SuSoS, PLL(20)-g[3.5]-PEG(2)) solution at a concentration of 25 μg/mL for 1 h to prevent cell adhesion to tissue culture plastic. Droplets were transferred from the glass vial in which they were generated to the coated 48 well plate. The tip of a 1000 μL pipette tip was cut to enlarge the opening and subsequently coated with a 3% BSA solution to prevent droplet adhesion and aggregation during transfer. 200 μL of the Novec oil based emulsion was then carefully pipetted into a 48 well plate. Cells were concentrated by centrifugation and resuspended in the appropriate medium. The cell suspension was added to the emulsion and cells were allowed to adhere for 30 min before additional medium was added and the cells returned to the incubator.

### 2.7. Calculation of the seeding density on emulsions

Given the average diameter of the droplets generated by vortexing was 200 μm, the corresponding calculated surface area was found to be 1.26 10^5^ μm^2^ (or 0.0013 cm^2^). It was estimated that a volume of 200 μL of emulsion would contain approximately 25,000 droplets (based on their corresponding volume), corresponding to a surface area of 32.5 cm^2^. Thus the number of cells seeded was adjusted accordingly to result in the same cell density as that used for seeding on 2D solid substrates.

### 2.8. Cytotoxicity assay

To assess cytotoxicity, cells were stained using a live/dead cytotoxicity kit containing calcein AM and ethidium bromide (ThermoFisher, L3224), and hoechst 33342 (ThermoFisher, H1399). A staining solution was prepared by adding 0.5 μL of calcein AM (live cell stain), 2 μL of ethidium bromide (dead cell stain), and 1 μL of hoechst (nuclear stain) to 1000 μL of the appropriate media, resulting in concentrations of 2 μM, 8 μM and 20 μM respectively. Cells were incubated with this staining mixture at 37℃ for 30 min in the incubator. Following incubation, cells were imaged using a fluorescence microscope.

### 2.9. Interfacial Rheology

Interfacial shear rheology was characterised with a Discovery Hydrid-Rheometer (DHR-3) from TA Instruments fitted with a Du Nouy Ring geometry and a Delrin trough with a circular channel. The Du Nouy ring used for these measurements is made of a platinum-iridium, with a wire thickness of 400 µm and a radius of 10 mm. To carry out measurements, the Derlin trough was filled with oil (fluorinated Novec 7500, 4 mL), and the ring was gradually lowered to the oil-air interface, using axial force monitoring to inform of the precise contact position. After contact, the ring position was further lowered by 200 µm. This allowed positioning the medial plane of the ring at the liquid interface. PBS (4 mL) was carefully added to the trough to cover the oil sub-phase and the full ring cross-section. Measurements were initiated with a time sweep (frequency, 0.1 Hz; displacement of 10^−3^ rad/1% strain). All measurements were carried out at room temperature. Samples were allowed to incubate and equilibrate for 15 min, prior to injection of PLL in the upper phase at a final concentration of 1 mg/mL (from a 100X concentrated stock solution). Measurements were continued for 1 h to allow polymer adsorption at the interface and achievement of a plateau of interfacial shear moduli. The upper phase was then exchanged with buffer (PBS) and then culture medium, each for 30 minutes at a rate of 1 mL/min (using an Elveflow control system). Geltrex (100X dilution) was carefully introduced after 5 min of incubation and interfacial shear moduli were monitored for 1 h. This was followed by a frequency sweep, stress relaxation experiments and amplitude sweeps. Frequency sweeps were performed with a displacement of 10^−3^ rad. Stress relaxation experiments were carried out by applying a 1% strain ramp followed by a 2-minute hold to monitor the decay of interfacial stress. Amplitude sweeps were performed at a frequency of 0.1 Hz to ensure that the selected displacement and frequency were within the linear viscoelastic region.

### 2.10. Fluorescent labelling of proteins

Proteins such as BSA and PLL were tagged using the Alexa Fluor594 protein labelling kit (ThermoFisher, A10239). Briefly, the protein of interest was diluted from the stock concentration of 10 mg/ml to a concentration of 2 mg/mL with a 0.1 M solution of Na_2_CO_3_. 50 μL of 1 M 0.5 mL of Na_2_CO_3_ was subsequently added to the 2 mg/mL protein solution. This solution was then added to one of the dye vials provided with a kit and left on a magnetic stirring platform for 1 h at room temperature. The mixed solution was then purified using the included spin columns following the manufacturers guidance. The fluorescently labelled protein was used for visualisation purposes by adding to a non-labelled protein solution at a ratio of 1:10 (labelled protein:nonlabelled protein).

### 2.11. Immunostaining of cells

Cells were prepared for immunostaining by first removing culture media and washing thrice with PBS. Cells were then fixed with 4% paraformaldehyde (PFA) for 15 min at room temperature, followed by permeabilisation with 0.1% Triton X-100 in PBS. Subsequently cells were blocked with a 3% BSA solution in PBS for 1 h at room temperature. Immunostaining was performed by incubating the cells with a staining solution prepared in a 1% PBS solution containing primary antibodies: Recombinant anti-Myogenin antibody (Abcam, ab124800) at 1:300, and anti-α-actinin (Sigma, A7811) at 1:500 for 1 h at 4°C. Primary antibody solution was removed, cells washed thrice with PBS before the addition of a secondary staining solution containing DAPI (ThermoFisher, 62248), Rhodamine Phalloidin (ThermoFisher, R415), Donkey anti-Rabbit Secondary AF647 (ThermoFisher, A31573), and Goat anti-Mouse Secondary AF488 (ThermoFisher, A11029), all diluted 1:1000 in 1% PBS solution, for 1 h at room temperature. After staining, cells were washed with PBS and subsequently imaged using a confocal microscope. For cells cultured on pinned droplets or emulsion, the process of immunostaining followed a similar protocol, however as it was not possible to remove all media in these wells, half washes were carried out 6 times to ensure all previous media had been removed, and staining was carried out using antibodies and fluorescent dyes at a 2x concentration so that upon addition to the wells, this would result in a final concentration of 1x.

### 2.12. Analysis of microscopy images

Cell counts for nuclear markers (e.g., myogenin) were obtained by identifying all nuclei with DAPI and segmenting them using StarDist in FIJI (Weigert & Schmidt, 2022). The resulting nuclear mask was overlaid onto the marker channel, and cells with intensities above a background threshold were scored as positive. The percentage of positive cells was calculated relative to total nuclei. Nuclear roundness values were extracted directly from the StarDist mask using FIJI’s Measure function. Cell viability was determined by counting Calcein AM–positive (live) and ethidium bromide–positive (dead) cells. Dead cells were quantified by thresholding and particle analysis.

### 2.13. Nuclear alignment calculations

The alignment of the nuclei in the microscopy images was calculated by the angle of the major axis of the nuclei as measured from the masks generated by StarDist. The angle measurements for each condition were normalised by alignment with a global mean to account for variances in the direction of the nuclei in the analysed image. From this, polar plots were generated in python to visualise the level of alignment on a per condition basis. To statistically analyse the level of alignment between the nuclei, a Raleigh test was carried out.

### 2.14. Statistical Analysis

Statistical analysis was performed in GraphPad Prism using a one-way ANOVA followed by Brown–Forsythe–corrected t-tests to account for unequal variances. For Raleigh tests, the Rayleigh test statistic (Z score) reflects the strength of the alignment among nuclei, with larger values indicating a stronger tendency for the nuclei to orient in a common direction. The p-value quantifies the probability that the observed alignment could have occurred by random chance under the null hypothesis of uniform orientation. A p-value of p<0.05 suggests that the nuclei exhibit statistically significant alignment.

## 3. Results and Discussion

### 3.1. Temporal evolution of the morphology of directly reprogrammed skeletal myocytes on rigid substrates

Following direct reprogramming of iPSCs (DR-iPSCs) towards skeletal myocytes, the evolution of their morphology and programming efficiency as a function of time post induction was investigated upon spreading on rigid substrates. Geltrex was applied to coat tissue culture polystyrene (TCPS), to promote the adhesion and spreading of DR-iPSCs. Even at early time points (day 3) skeletal myocytes adopted a morphology consistent with maturing skeletal myocytes (thin and elongated, Figure 1A). At this time point, the expression of the skeletal myocyte specific marker myogenin was found to be over 75% (Figure 1B). Considering the priming of DR-iPSCs prior to cryopreservation, this expression level is in good agreement with previous reports in which cells expressed high levels of myogenin, myosin heavy chain and the transcription factor MYOD1 (Pawlowski, et al., 2017). Reflecting the morphology of the cells imaged at this time point, nuclear roundness, restricted by cell spreading and alignment, was found to be low (Figure 1C), with a pronounced degree of nuclear alignment over substantial substrate areas (Figure 1D).

**Figure 1.**
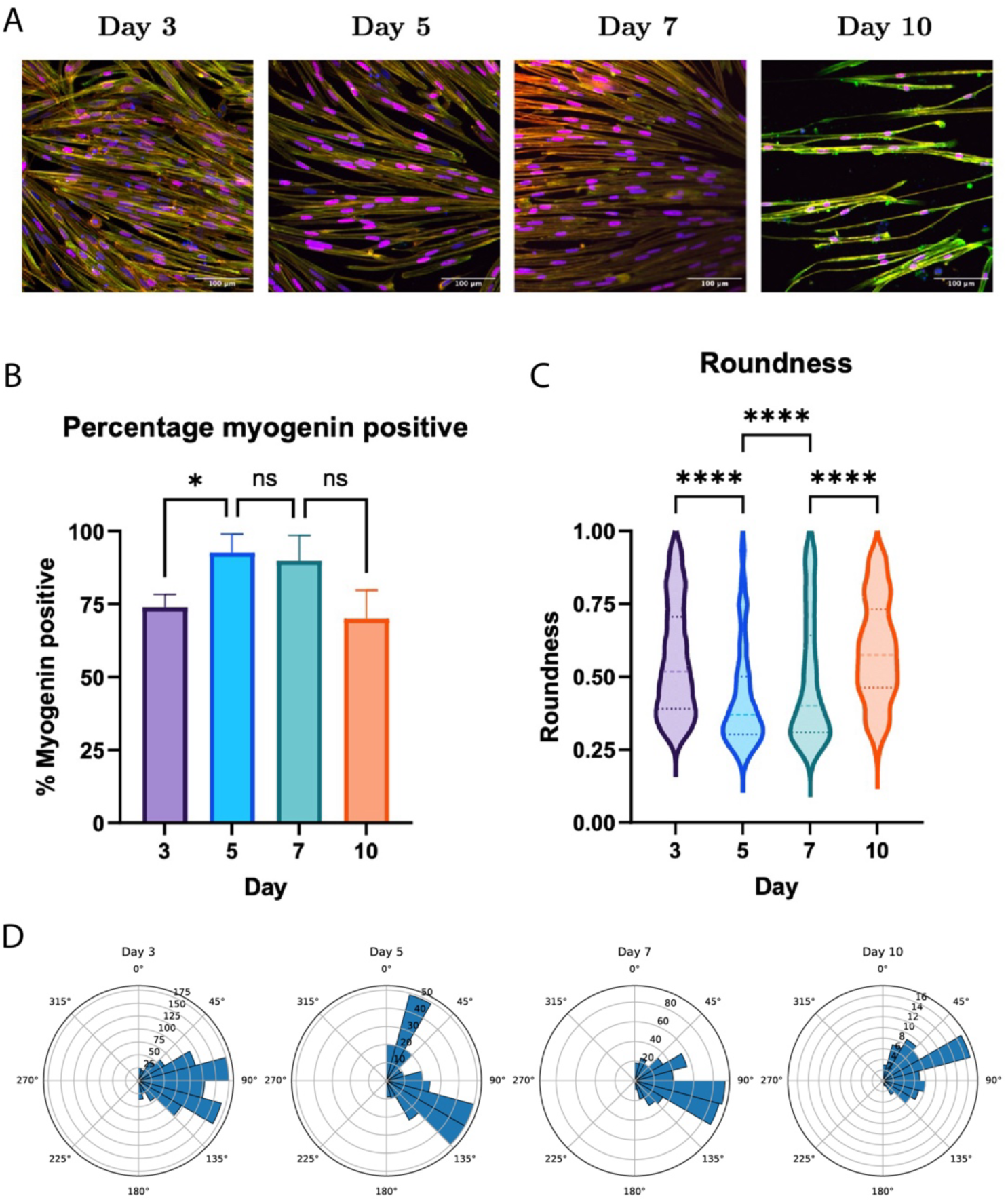
Morphology of reprogrammed skeletal myocytes cultured on Geltrex-coated TCPS at different time points, in the presence of doxycycline (1 μg/mL). A) Representative composite fluorescence microscopy images at four key culture time points (blue, DAPI; magenta, myogenin; red, F-actin; green, α-actinin). Scale bars, 100 μm. B) Quantification of myogenin positive cells at corresponding time points. C) Evolution of nuclear roundness distributions at corresponding time points. Median, upper and lower quartiles are indicated. D) Radial plots quantifying the orientation (major axis angle) of nuclei as a function of time. N=3. *=P<0.05, ****=P<0.0001.

At days 5 and 7, the percentage of myogenin positive cells increased to > 90% (Figure 1A and B). This correlated with a reduction in nuclear roundness and increase in nuclear elongation (Figure 1C). While the percentage of nuclei positive for myogenin remained comparable at days 5 and 7, a further reduction in nuclear roundness was observed. Although the median roundness increased only slightly, there was a marked increase in the proportion of nuclei with roundness values between 0.75 and 1, rising from 8% to 18%. This shift in nuclear morphology did not correspond to changes in myogenin expression between these time points, but it precedes the significant population change observed between days 7 and 10 (Figure 1B). While the reduction in myogenin expression at day 10 was not statistically significant compared to expression at day 7, it correlated with a significant reduction in cell densities (Figure 1A). These changes in cell density most likely result from cell detachment at this time point, perhaps as a result of cell-mediated disruption of the protein layer bound to TCPS. Therefore, the increase in nuclear roundness observed between days 5 and 7 may reflect the onset of cell detachment from corresponding substrates, potentially driven by cell contractility. Gradual detachment, combined with media changes, likely resulted in the loss of cell adhesion to the culture dish, and the low cell densities apparent at day 10.

In vivo, it is crucial for skeletal myocytes to form aligned bundles of cells. This organisation is key to the muscle’s ability to innervate correctly and for the formation of neuromuscular junctions (Ko, et al., 2019) Alignment of the sarcomeres allows coordinated contractions, thus generating maximal forces. Furthermore this alignment plays an important role in the differentiation process of myocytes and their ability to fuse and form functional myotubes (Aubin, et al., 2010). Reflecting this correlation between myocyte maturation and cell alignment, programmed myocytes elongated significantly and aligned as early as day 3 post induction culture. This alignment was maintained throughout the culture period investigated, suggested a lack of motility and cytoskeletal reorganisation upon cell detachment at later time points.

### 3.2. Impact of nanoscale mechanics on the phenotype of directly reprogrammed skeletal myocytes

Having examined the evolution of programmed myocytes at the surface of rigid substrates, their ability to adhere and spread to protein nanosheet-stabilised oil-water interfaces was next investigated. To enable cell adhesion at oil–water interfaces, protein nanosheets that stabilise and confer strong scaffolding properties to corresponding interfaces are required. The resulting interfacial shear mechanics is strongly impacted by the type of proteins, co-surfactants and processing conditions during assembly (Peng & Gautrot, 2021; Kong, et al., 2022; Chrysanthou, et al., 2023; Mojares, et al., 2024; Chrysanthou, et al., 2024). In addition to tensioactive and scaffolding properties, protein nanosheets are also required to display bioactive properties, suitable to engage specific integrin receptors promoting cell adhesion. For example, iPSC adhesion and proliferation at liquid-liquid interfaces required the functionalisation of β-lactoglobulin (BLG) nanosheets with vitronectin (Mojares, et al., 2024). However, on tissue culture plastic coated with vitronectin, whilst cell adhesion was overall high, resulting in high cell densities, cell elongation and myogenin expression were not as pronounced and gradually reduced upon prolonged culture times, suggesting significant cell detachment (Supplementary Figure S1). Directly reprogrammed iPSCs were therefore allowed to adhere to Geltrex functionalised protein nanosheets (assembled on Novec 7500 oil), in supplemented myocyte medium, considering the importance of Geltrex matrix on the phenotype of directly reprogrammed iPSCs (Pawlowski, et al., 2017).

The impact of Geltrex-functionalisation of a range of protein nanosheets on the directly reprogrammed myocytes was investigated. BLG was selected again for protein nanosheet assembly, as well as poly(L-lysine) (PLL) of various molecular weights, which were found to support the long term maintenance of bone marrow-derived mesenchymal stem cells and display high interfacial toughness (Peng & Gautrot, 2021; Peng, et al., 2023). Poly(D-lysine) (PDL) was also examined due to its routine use as a pre-coating for Geltrex deposition in neuronal cultures and as it is less susceptible to cell-mediated degradation. Skeletal myocytes adhered and spread extensively at the surface of BLG nanosheets functionalised with Geltrex (coupled via the heterodifunctional Sulfo-SMCC), displaying elongated morphologies and extensive alignment (Supplementary Figure S2-S3). Similarly, Geltrex-functionalised PLL and PDL nanosheets supported the formation of dense, elongated myocyte cultures. Immunostaining of myocytes cultured at liquid-liquid interfaces confirmed the expression of both myogenin and α-actinin (Figure 2A and Supplementary Figure S4). Myocytes cultured on the BLG-Geltrex interfaces exhibited a significant reduction in the percentage of myogenin-positive nuclei, relative to the TCPS control. Although myocytes cultured at liquid-liquid interfaces stabilised by PLL nanosheets also showed a decreased fraction of myogenin-positive cells compared to TCPS, these differences were not statistically significant (Figure 2B).

**Figure 2.**
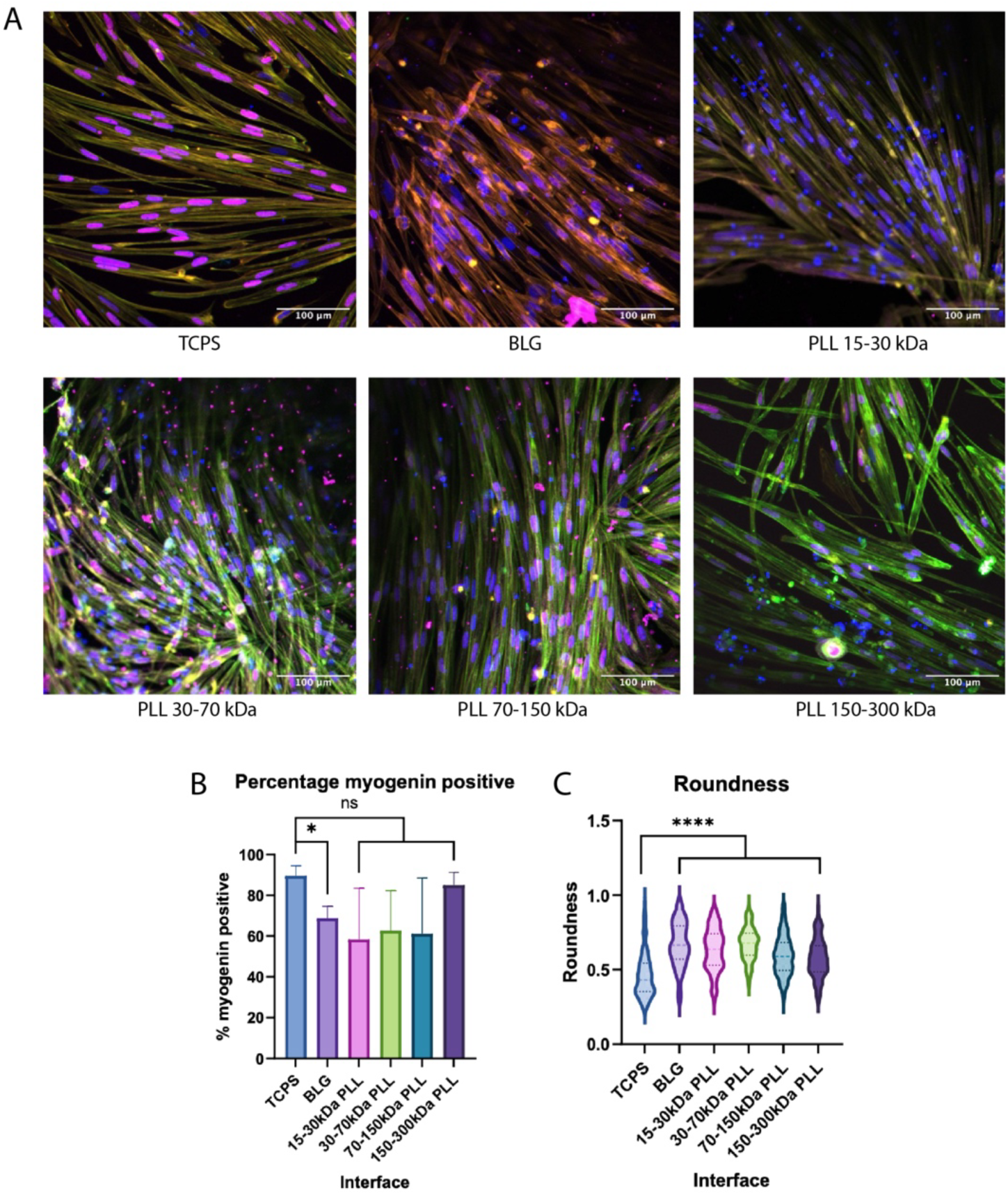
Reprogrammed skeletal myocytes cultured at liquid-liquid interfaces stabilised with BLG and PLL nanosheets (with different molecular weights). A) Representative fluorescence microscopy images of myocytes cultured on a range of protein nanosheets (blue, DAPI; magenta, myogenin; red, F-actin; green, α-actinin). B) Corresponding percentages of myogenin-positive nuclei. C) Quantification of the roundness of nuclei at day 5. Median, upper and lower quartiles are indicated on plots with dashed lines. N=3. *=P<0.05, ****=P<0.0001.

The analysis of nuclear morphologies revealed that myocytes cultured on BLG-Geltrex displayed significantly rounder nuclei, relative to TCPS (Figure 2C). This increase was primarily driven by the presence of a subpopulation of smaller rounded cells which were almost uniformly negative for myogenin. Such rounded nuclei were observed across all liquid–liquid interfaces, contributing to a statistically significant increase in mean nuclear roundness compared to TCPS for all conditions. However, myocytes cultured on high–molecular weight PLL (150–300 kDa) exhibited a lower mean nuclear roundness than those cultured on the other interfaces. The interfacial toughness of PLL nanosheets was found to increase by nearly 2 orders of magnitude when the molecular weight of PLL increased from 2 Da to 300 kDa (Peng, et al., 2023), suggesting that increased interfacial toughness reduces cell detachment and rounding. This correlates with an increase in myogenin-positive cells in cultures at nanosheets based on PLL with the highest molecular weight examined.

### 3.3. Geltrex does not significantly impact the interfacial shear mechanics of PLL nanosheets

Based on these observations, the mechanics of PLL nanosheet-stabilised interfaces were further characterised to identify whether Geltrex adsorption contributed to differences observed in the phenotype of skeletal myocytes adhering to corresponding liquid-liquid interfaces. The interfacial shear mechanics of PLL nanosheets formed from 30–70 kDa PLL was investigated. As previously reported, the injection of PLL in the aqueous phase led to a rapid increase of the interfacial shear modulus of corresponding interfaces, reaching 1-2 N/m after 1 h of incubation (Figure 3A), in good agreement with previous reports (Peng, et al., 2023). Subsequent washing of the aqueous phase to remove excess PLL and addition of Geltrex did not induce any significant change in interfacial shear moduli. In addition, the frequency sweep of resulting PLL-Geltrex nanosheets displayed highly elastic profiles with negligible changes in interfacial shear mechanics as a function of oscillation frequency (Figure 3B). The strain sweeps also indicated a broad linear viscoelastic domain, with moduli reducing only above 1% strains (Figure 3C), comparable to that of PLL nanosheets prior to Geltrex adsorption (Peng, et al., 2023). Finally, interfacial stress relaxation profiles displayed a high degree of elasticity, with viscous relaxation components below 30% (Figure 3D), below those previously reported for unfunctionalized PLL nanosheets of such molecular weight (Peng, et al., 2023). This indicates that whilst the moduli of PLL nanosheets are not significantly impacted by Geltrex adsorption, their elasticity, a factor previously found to impact the long-term proliferation of mesenchymal stem cells.

**Figure 3.**
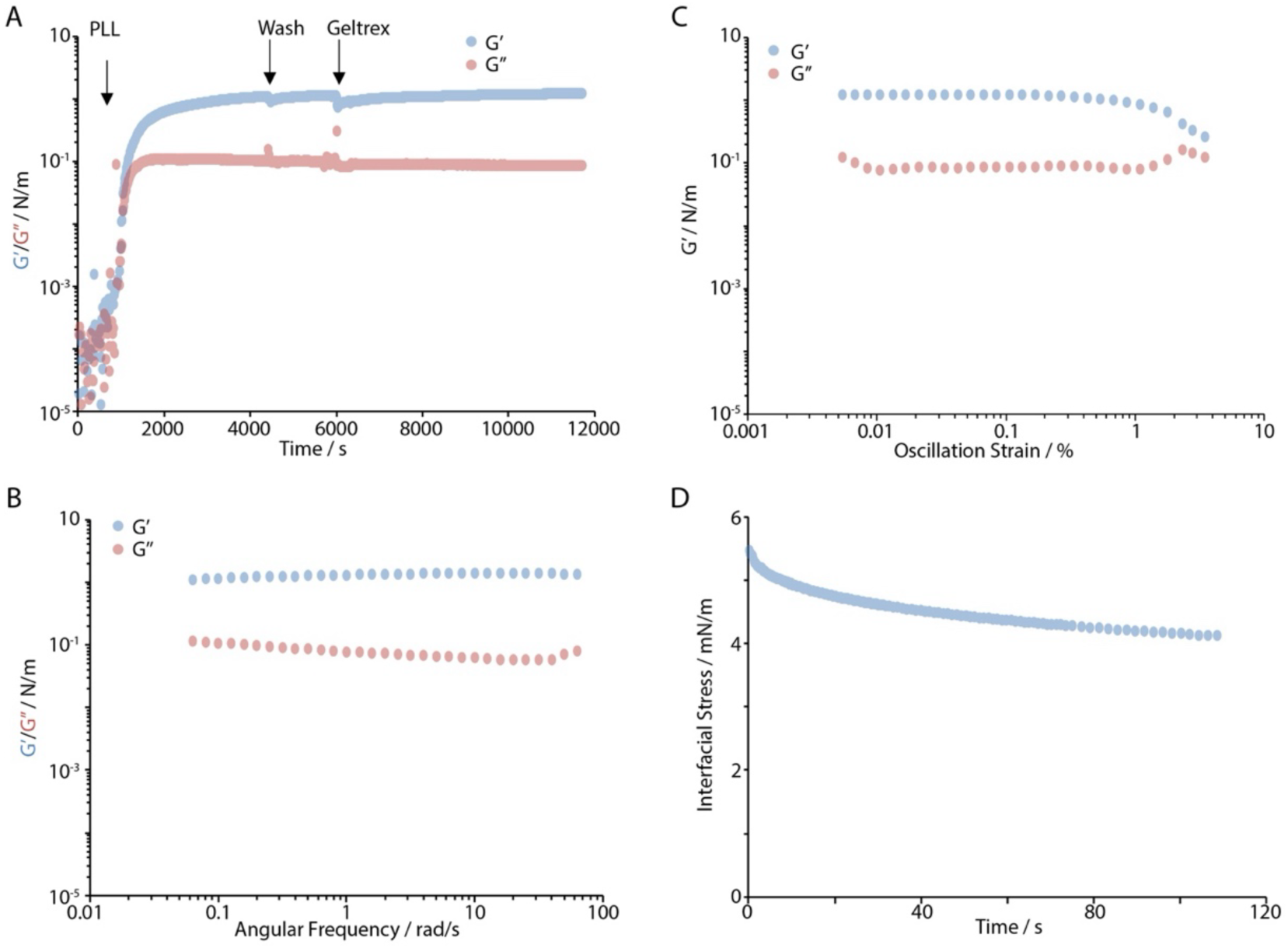
Interfacial rheology profile of PLL nanosheets upon adsorption of Geltrex. A) Evolution of the interfacial shear storage modulus of PLL nanosheets (30-70 kDa) assembling at Novec 7500-PBS interfaces (Novec 7500 containing 10 μg mL^−1^ PFBC; aqueous solution is PBS with pH adjusted to 10.5; strain of 10^−3^ rad and 0.1 Hz). Arrows indicate the time points at which the aqueous phase is washed with PBS to remove excess PLL and then at which Geltrex is injected into the aqueous phase (0.12 mg/mL). B) Frequency sweep of the resulting PLL-Geltrex interfaces (strain of 10^-3^ rad). C) Corresponding amplitude sweep profile (at a frequency of 0.1 Hz). D) Stress relaxation recorded at a strain of 10^−3^ rad. Experiment were carried out in triplicates and representative profiles are showed.

### 3.4. Programmed skeletal myocytes disrupt PLL nanosheet integrity

Although the culture of programmed skeletal myocytes on liquid-liquid interfaces stabilised by PLL nanosheets supported their differentiation and maturation (Figure 2), the increased density of rounded cells apparent from images suggested ongoing detachment. As cells spreading on TPS had not undergone as extensive detachment at the same time point (Figure 1), this suggested that reprogrammed skeletal myocytes were actively disrupting their interface, leading to their retraction.

To evaluate the nanosheet integrity during culture, fluorescently labelled PLL was incorporated and nanosheets were monitored over a 5 day period. On day 0, hours after cell seeding, it was observed that fluorescence was uniformly distributed across the interface, consistent with intact nanosheets, irrespective of the molecular weight of the PLL used (Figure 4). By day 5, noticeable regions lacking fluorescent PLL were evident, in particular on lower molecular weight PLL nanosheets, indicating rupture and gradual failure (Figure 4 and Supplementary Figure S5). Given the highly contractile nature of myocytes, these observations suggest that cell-generated forces are sufficient to induce interfacial fracture of the PLL interfaces. These observations are comparable to those previously made upon culture of mesenchymal stem cells at liquid-liquid interfaces, for which high molecular weight PLL had been found to display increased toughness and capacity to support long term culture (Peng, et al., 2023).

**Figure 4.**
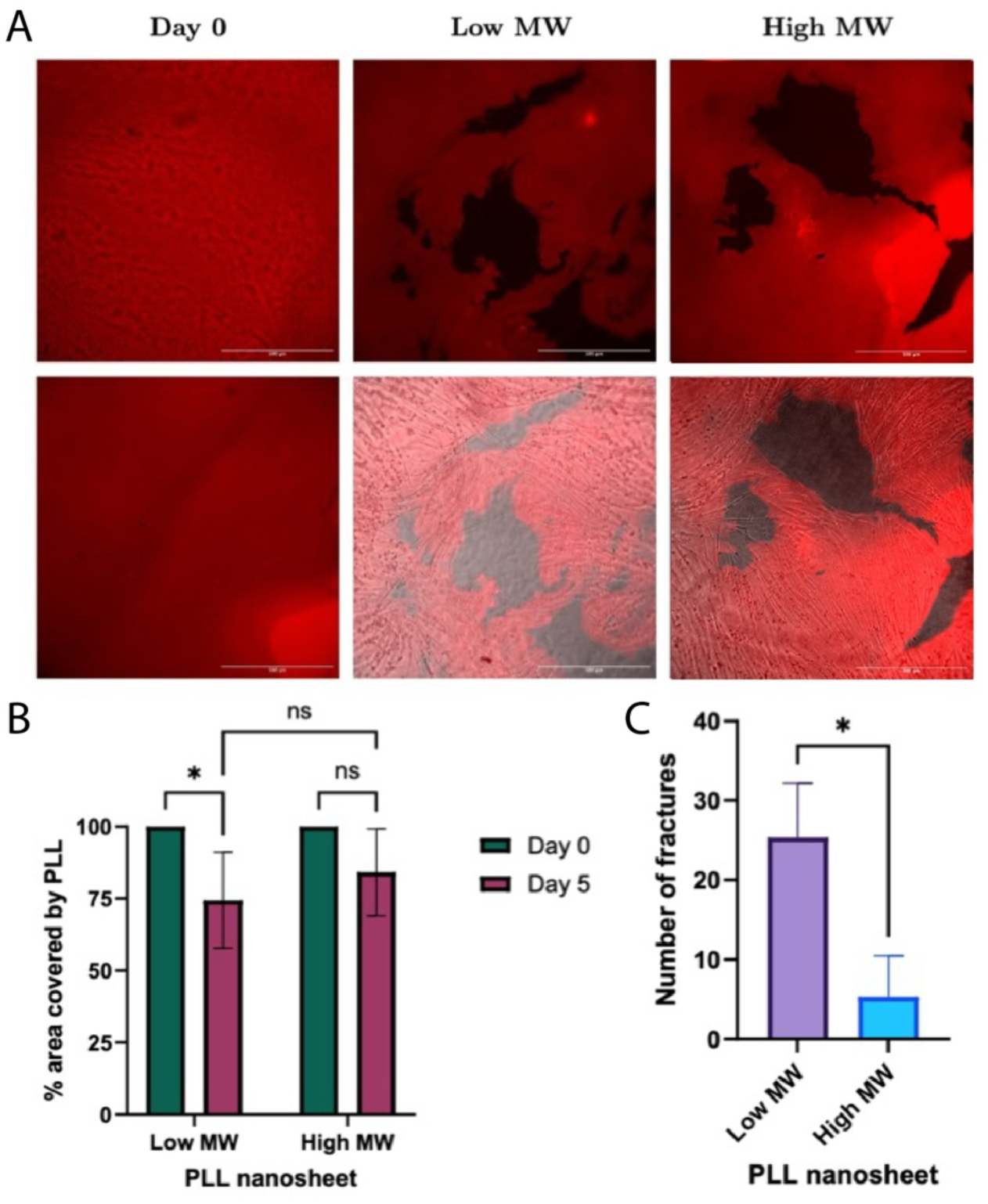
Impact of the molecular weight of PLL on the myocyte-mediated disruption of corresponding nanosheets. A. Merged fluorescence and brightfield images of programmed skeletal myocytes cultured at liquid-liquid interfaces stabilised by PLL nanosheets with high (70-150 kDa) and low (15-30 kDa) molecular weight. Interfaces were generated using Novec oil and cultures were investigated at days 0 and 5. Top row: fluorescence only. Bottom row: composites of fluorescence and brightfield images. B. Quantification of areas covered by PLL nanosheets at day 5. C. Quantification of the number of nanosheet fractures observed per surface area. N=3. *=P<0.05.

The degree and morphology of fracture were slightly dependent on the molecular weight of the PLL used to stabilise interfaces. Nanosheets formed with the high molecular weight PLL fractured into fewer regions, whereas low molecular weight PLL resulted in more extensive fragmentation (Figure 4B and 4C). Despite similar initial coverage and homogeneity for both PLL molecular weights examined, a significant reduction in PLL-covered area was observed for low molecular weight nanosheets by day 5. Whereas high molecular weight PLL also saw a decrease, this was not found to be as significant (statistically, Figure 4B). Analysis of the number of fractures observed further indicated weaker nanosheets formed in the case of low molecular weight polymer (15-30 kDa), compared to 70-150 kDa materials (Figure 4C and Supplementary Figure S5). This is in agreement with previous work indicating that increasing PLL molecular weight enhances nanosheet toughness (Peng, et al., 2023), improving resistance to myocyte-induced mechanical stress.

These results suggest that fracture of nanosheets formed with low molecular weight polymers lead not only to increased crack formation but also to progressive loss of functionalised interfacial area. Fractured areas in which nanosheets had retracted were also found to be devoid of myocytes (Figure 4), indicating that these cells were unable to bridge across gaps and were unable to adhere to exposed liquid-liquid interfaces. Therefore, nanosheet mechanical resilience is a critical determinant of interfacial stability under cell-mediated mechanical stress. By increasing interfacial toughness, high molecular weight PLL reduces fracture and preserves functional surface area, thereby providing mechanically more robust substrates for highly contractile cells and likely contributing to the modest improvements in myocyte roundness observed at the highest molecular weight nanosheet investigated (Figure 2).

### 3.5. Liquid-liquid interfaces support the culture of programmed glutamatergic neurons

Although skeletal myocytes were found to mature at liquid–liquid interfaces, examination of tagged nanosheets implied that the high cell-mediated contractile forces typical of skeletal myocytes (Kah, et al., 2025; Nakamura, et al., 2025) were responsible for nanosheet disruption and the gradual detachment of cells from corresponding interfaces. To assess whether these limitations were cell-type specific, the direct reprogramming of iPSCs into glutamatergic neurons at liquid-liquid interfaces was examined. In contrast to skeletal myocytes, neuronal lineages are widely reported to develop weaker contractile forces and cell spreading is more restricted to protrusions and axonal growth (Hyland, et al., 2014; Kumarasinghe, et al., 2022).

Programmed glutamatergic neurons were cultured on conventional 2D TCPS and on pinned liquid droplets stabilised with BLG, PDL, or PLL at molecular weights previously used for skeletal myocytes. Both PDL and PLL promote cell adhesion through electrostatic capture of soluble proteins, although PDL is often favoured for long-term neuronal cultures due to its resistance to protease-mediated degradation (Li & Yeung, 2008), thus both PDL and PLL were evaluated. Although BLG performed poorly with skeletal myocytes, it was included in this evaluation, owing to the softer mechanical properties of resulting nanosheets, compared to those based on PLL (Chrysanthou, et al., 2023; Peng, et al., 2023), as less contractile neurons were anticipated to limit nanosheet fracture and their growth was proposed to tolerate softer interfaces with poorer toughness.

Fluorescence microscopy images of directly reprogrammed glutamatergic neurons growing on TCPS and at liquid-liquid interfaces indicated comparable levels of spreading with extensive axonal projections associated with mature neuronal morphologies (Figure 5A). To evaluate neuronal lineage commitment, expression of the neuronal marker β3-tubulin (TUBB3) was assessed via immunofluorescence. Cells cultured on TCPS and liquid-liquid interfaces stabilised by BLG and PDL nanosheets were > 90% positive for TUBB3 (Figure 5B). Importantly, no significant differences in the proportion of TUBB3-positive cells were observed across any of the liquid–liquid interfaces tested, despite a slight decrease in expression levels for PLL-stabilised interfaces, suggesting that spreading and growth on soft and weak interfaces did not impair the direct reprogramming of iPSC towards glutamatergic neurons. The viability of glutamatergic neurons was also high on all interfaces studied and comparable to that of TCPS controls (Figure 5C).

**Figure 5.**
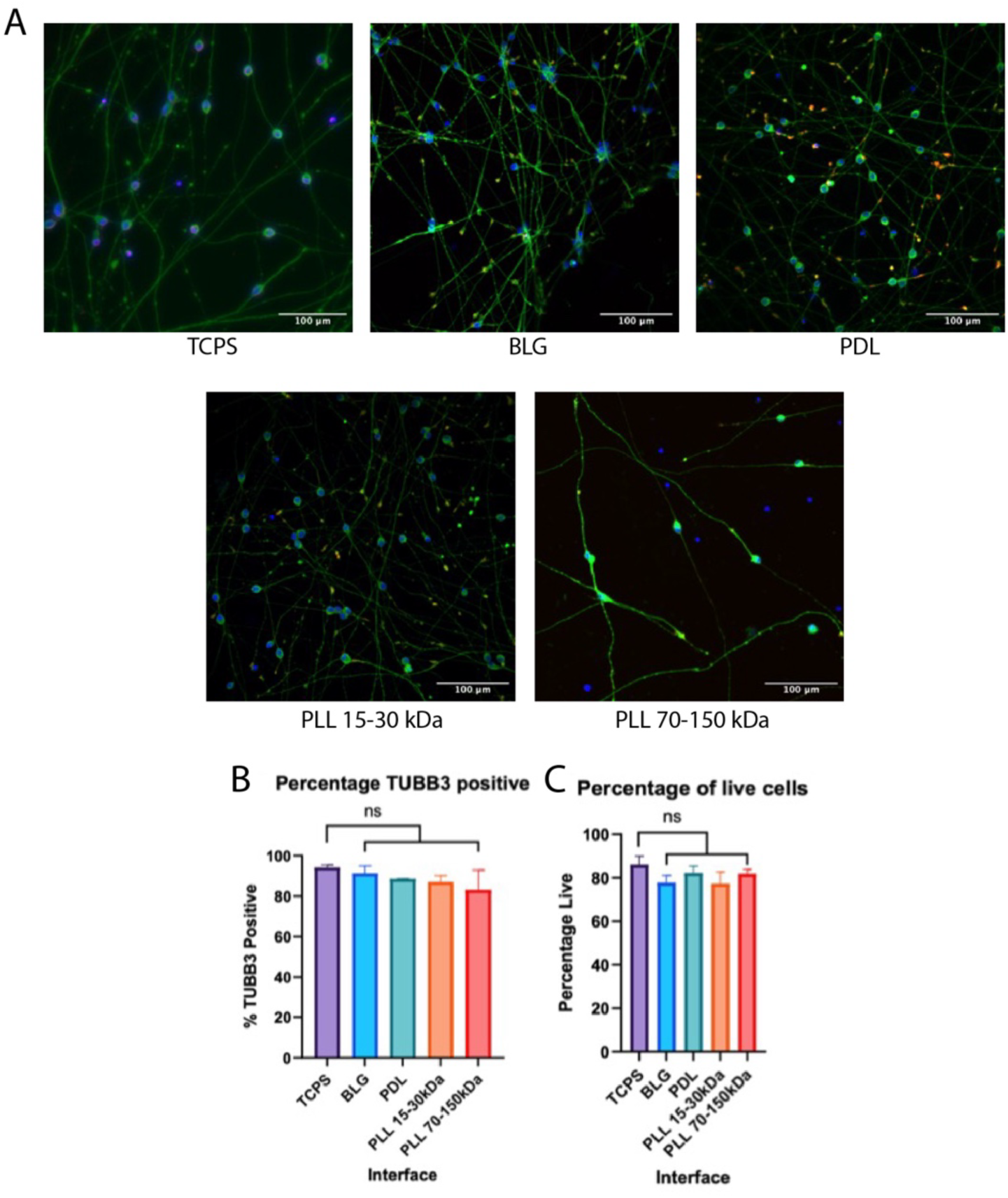
Culture of programmed glutamatergic neurons on liquid-liquid interfaces after 5 d. A. Representative fluorescent images of glutamatergic neurons cultured on TCPS or pinned droplets stabilised with BLG, PDL or PLL (low molecular weight 15-30 kDa and high molecular weight 70-150 kDa). Blue, DAPI; green, TUBB3; red, F-actin. B. Percentage of TUBB3 positive cells at corresponding interfaces at d 5. C. Cell viability at corresponding interfaces at d 5. N=3. ns = not significant.

Neuronal phenotype is known to be sensitive to substrate stiffness, often exhibiting biphasic responses in which neurite outgrowth and spreading are maximised at intermediate stiffnesses (Leipzig & Shoichet, 2009; Wu, et al., 2019), however, such responses are highly lineage dependent (Koch, et al., 2012). In the present system, the absence of stiffness-dependent effects may reflect the strong transcriptional control imposed by doxycycline-inducible neuronal programming, which could override mechanosensitive cues during the early differentiation and stabilisation period studied here. However, unlike polyacrylamide gels often used to investigate mechanotransduction and associated processes, protein nanosheet provide a control of nanoscale mechanical properties. In this respect, the equivalent bulk mechanical properties of soft protein nanosheets such as BLG, and that of stiffer interfaces based on PLL range from 1-6 MPa (interfacial shear storage moduli near 10-30 mN/m) to 200-300 MPa (interfacial shear storage moduli near 1-2 N/m), respectively (Kong, et al., 2018; Kong, et al., 2018). Therefore, cell adhesion at liquid-liquid interfaces is more likely to be responsive to interfacial viscoelasticity (Kong, et al., 2022) and toughness (Peng, et al., 2023) and the capacity of corresponding interfaces to resist large scale sustained deformation. Together, these data demonstrate that liquid–liquid interfaces stabilised by a broad range of protein nanosheets support both the survival and neuronal commitment of directly reprogrammed iPSC-derived glutamatergic neurons.

### 3.6. Maintenance of programmed cell phenotype on microdroplet suspensions

Following the validation of protein nanosheet-stabilised liquid–liquid interfaces for the adhesion and maturation of programmed myocytes and glutamatergic neurons, the capacity of suspended microdroplets for the maintenance of corresponding cells was explored. Indeed, bioemulsions (microdroplet suspensions displaying bioactive properties such as cell adhesion and growth factor presentation) have been proposed for the scale up of cell manufacturing, including for the production and maintenance of MSCs (Peng & Gautrot, 2021), iPSCs (Mojares, et al., 2024) and haematopoietic stem cells (Bosch-Fortea, et al., 2023). Bioemulsions offer advantages over solid and hydrogel microcarriers due to their simple processability (e.g. separation from cell culture and formulation) and low cost. To demonstrate the proof of concept of maintenance of iPSC derived programmed cells on bioemulsions, myocytes and glutamatergic neurons were cultured at the surface of microdroplets stabilised by poly-L-lysine (PLL, 70-150 kDa).

Skeletal myocytes were seeded onto PLL-stabilised emulsions and cultured for 5 days. Myocytes readily adhered to and spread across the surface of droplets, displaying morphologies comparable to those observed on TCPS and pinned droplets (Figure 6). High coverage levels were observed, with significant retention of maturation markers (myogenin and α-actinin). In addition, high-magnification imaging revealed the presence of sarcomeric striations, indicating the preservation of a highly structured contractile cytoskeleton, confirming the maintenance of functional reprogramming upon culture on protein nanosheet-stabilised droplets (Figure 6).

**Figure 6.**
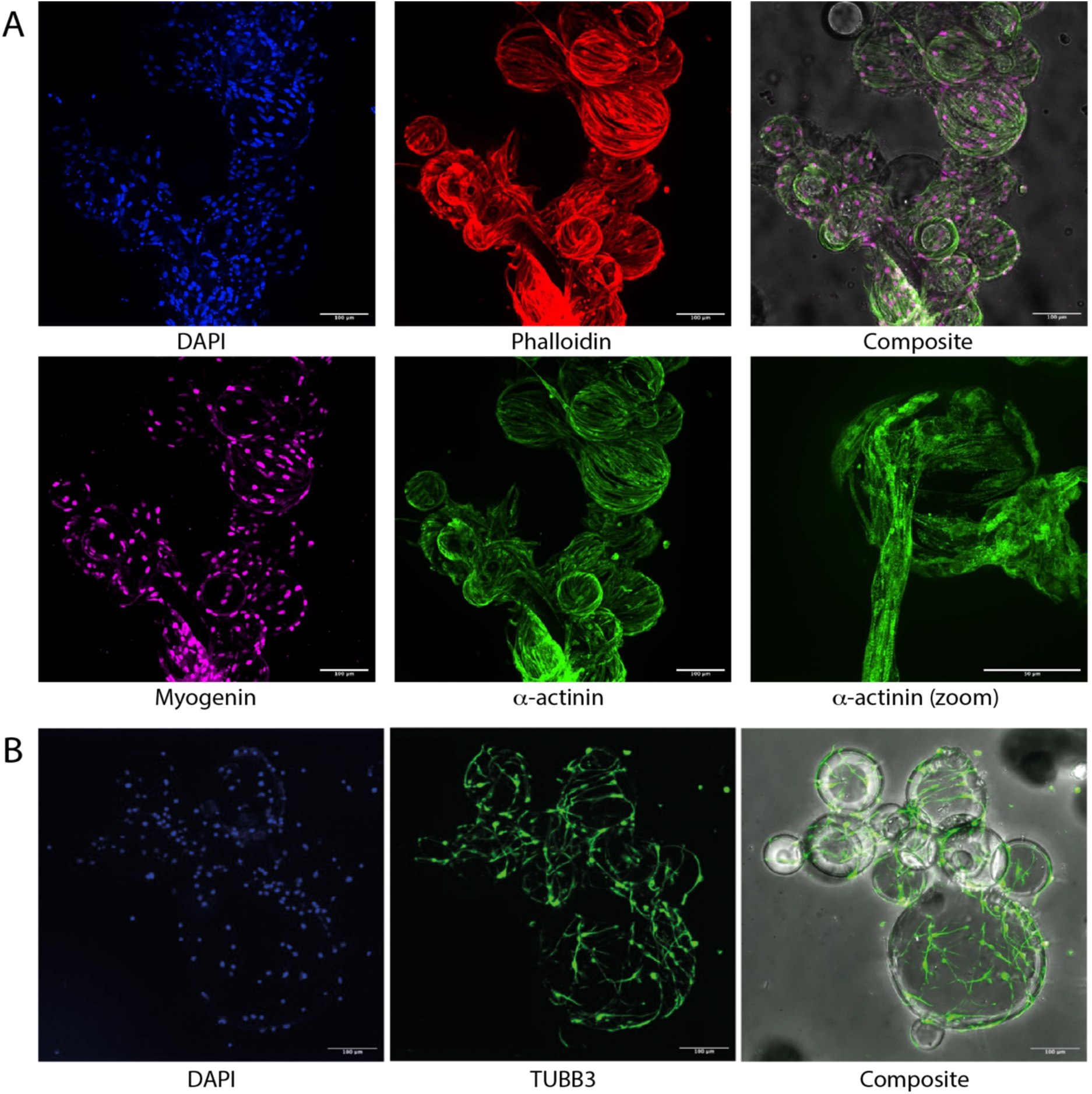
Direct cell reprogramming on bioemulsions. A. Programmed skeletal myocytes cultured on the surface of microdroplets (Novec 7500) stabilised with PLL and coated with Geltrex. Images were captured on d 5. Blue, DAPI-stained nuclei; Magenta, myogenin; Red, F-actin (phalloidin); Green, α-actinin. An example of droplets displaying spreading myocytes at higher resolution is also shown. B. Programmed glutamatergic neurons cultured on the surface of bioemulsions stabilised with PLL and coated with Geltrex. Images were captured on d 5. Blue, DAPI-stained nuclei; Green, TUBB3.

Similarly, glutamatergic neurons were seeded onto PLL-stabilised bioemulsions and cultured for 5 days (Figure 6B). Neurons spread extensively over the droplet surface, with clear neurite outgrowth visible along the curvature of droplets and interconnecting cell networks. In addition, cells retained a high level of expression of the neuronal marker TUBB3, demonstrating a sustained programmed neuronal phenotype within the emulsion-based culture system. Therefore, the direct reprogramming of iPSCs towards skeletal myocytes and glutamatergic neurons was found to be supported by protein nanosheet stabilised microdroplets, demonstrating the potential of bioemulsions for cell engineering and cell programming technologies.

## 4. Conclusions

The scaling of adherent cell culture systems for applications such as cell therapy, regenerative medicine, and biomanufacturing remains a critical challenge. Traditional 2D culture methods are limited in scalability, surface area-to-volume ratio, and microenvironment control. This study further demonstrates the potential of bioemulsions as novel microcarriers for stem cell culture and differentiation. Whilst this concept had been demonstrated in the context of MSC, iPSC and haematopoietic stem cell expansion, the present report broadens this concept to the maintenance of directly reprogrammed iPSCs differentiating towards skeletal myocytes and glutamatergic neurons. Therefore, the nanoscale mechanical properties associated with protein nanosheets stabilizing microdroplets provide strong cues enabling the phenotypic maintenance of programmed cells normally associated with adhesions requiring strikingly different supporting biomaterials design. This further illustrates that by controlling local mechanics, the cell adhesion machinery can provide microenvironmental cues that regulate cell phenotype and dominate over bulk mechanical properties.

Skeletal myocytes displayed clear maturation and alignment on Geltrex coated TCPS, however, the use of vitronectin as a substrate, despite the performance of this protein for the adhesion and maintenance of iPSCs (Badenes, et al., 2016; Mojares, et al., 2024), failed to maintain cell morphology and viability over time. Myocytes have been shown to express integrin α7β1 (Berthier & Blaineau, 1997) which binds specifically to laminin, an important component of Geltrex. While such binding does not directly affect myoblast differentiation, it has been shown to stimulate cell proliferation and promote cell cycle progression (Liu, et al., 2008), while its absence leads to a myopathic state (Guo, et al., 2006). This highlights the need for appropriate surface functionalisation with bioactive cell adhesive proteins, for the culture and maturation of programmed cells.

To promote cell myocyte adhesion and maturation at liquid-liquid interfaces, a range of protein nanosheets were explored. However, it is important to note that these systems were functionalised with Geltrex, post assembly. Therefore, the proteins selected to stabilise droplets and assemble at liquid-liquid interfaces were intended as scaffolding elements, controlling interfacial mechanics as well as tensioactive properties, but their functionalization with Geltrex presumably remains critical to the adhesion and maturation of directly reprogrammed cells. The identification of fully defined proteins or peptides promoting direct reprogramming could be particularly interesting to further develop these platforms.

Whilst programmed myocytes were found to be sensitive to the strength of protein nanosheets, glutamatergic neurons developed extensive axonal protrusions on a broader range of interfaces and displayed high levels of expression of the maturity marker TUBB3. This further evidence the versatility of nanosheet technologies and bioemulsions for stem cell technologies and manufacturing. However, nanoscale mechanics has to be adjusted depending on the phenotype of the targeted cells. Whilst cell programming rates were found to be high overall, whether in the context of myocytes or glutamatergic neurons, some differences in maturation and the stability of the cell phenotypes achieved were clearly evident. Therefore, in these highly engineered models, microenvironmental cues remain highly relevant to the design of associated manufacturing and assay development platforms.

## Acknowledgements

Funding for this work from the European Research Council (ProLiCell, 772462, ProBioFac, 966740, ProNaGen, 101138464 and uPSCale, 101189457) is gratefully acknowledged.

