## Supplementary Information for "Impact of Nanoscale Mechanics of Liquid-Liquid Interfaces on the Forward Programming of Induced Pluripotent Stem Cells"

Daniel Hayler[1], Johnson Lee[1], Davide Danovi[2,3,4] and Julien E. Gautrot[1*]

[1] School of Engineering and Materials Science, Queen Mary University of London, Mile End Road, London E1 4NS, United Kingdom.

[2] Centre for Gene Therapy and Regenerative Medicine, King’s College London, London, UK

[3] Wellcome MRC Cambridge Stem Cell Institute, University of Cambridge, Cambridge, UK

[4] Bit.bio, The Dorothy Hodgkin Building, Babraham Research Campus, Cambridge CB22 3FH, UK

* Correspondence: Julien E. Gautrot (j.gautrot@qmul.ac.uk)

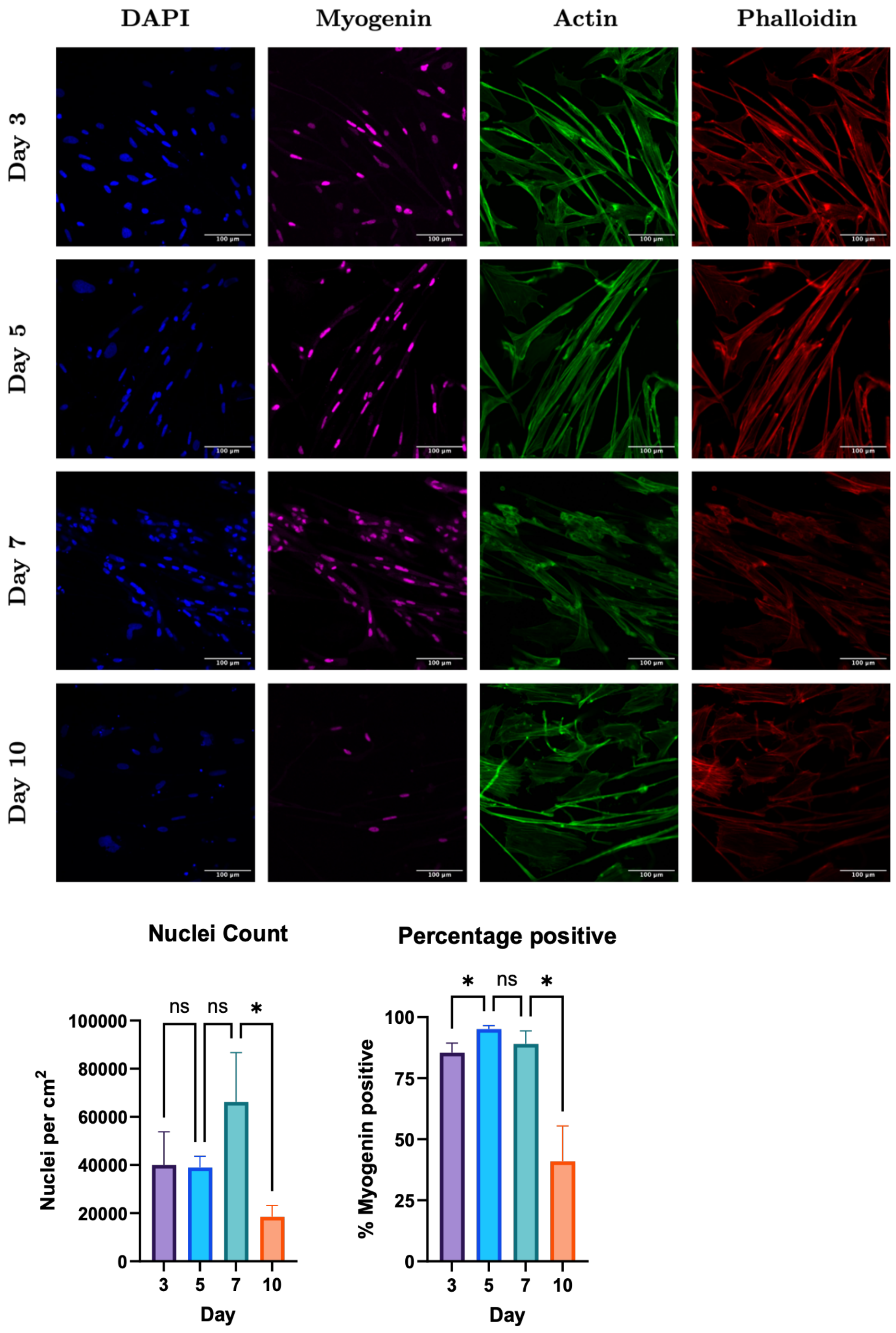

***Supplementary Figure S1.*** *Programmed skeletal myocytes cultured on Vitronectin-coated tissue culture plastic, characterised by immuno-staining and confocal microscopy after different culture times (day 3 to 10). Cell densities are quantified via nuclear count per surface area and the maintenance of skeletal myocyte phenotype was investigated via immunostaining for myogenin.*

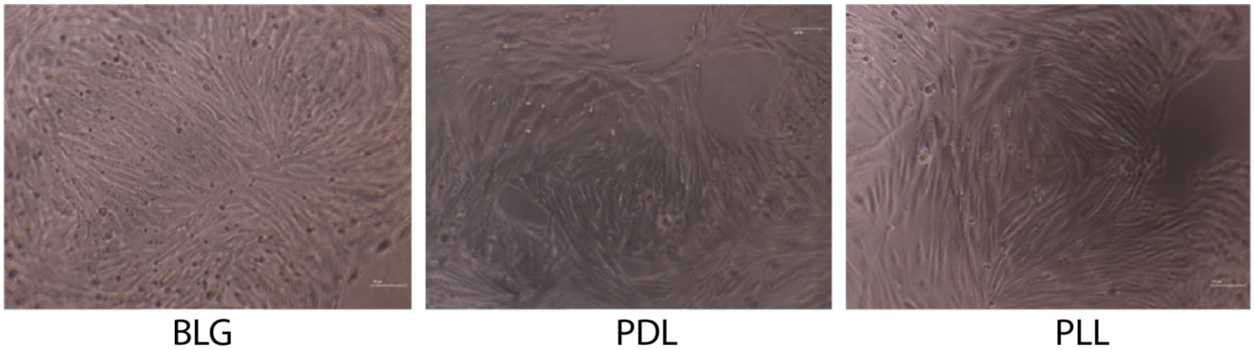

***Supplementary Figure S2.*** *Programmed skeletal myocytes on liquid-liquid interfaces composed of various protein nanosheets coated with Geltrex. Images captured at day 5.*

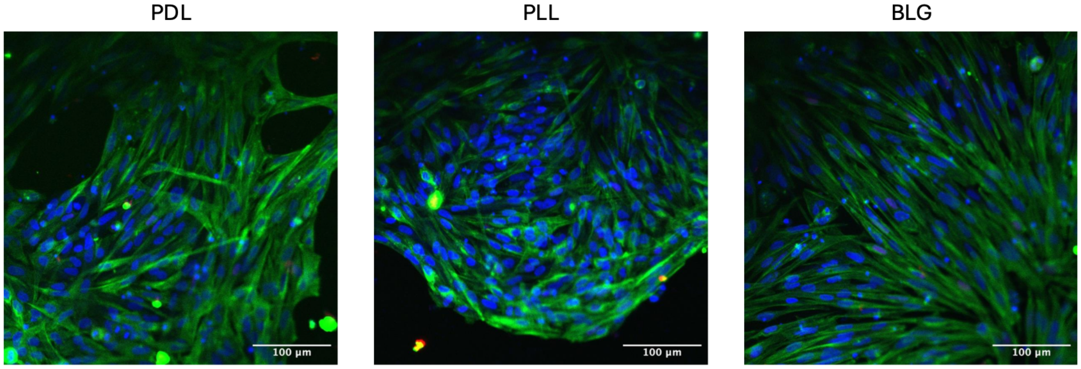

***Supplementary Figure S3.*** *Programmed skeletal myocytes on liquid-liquid interfaces composed of various protein nanosheets coated with Geltrex. Images captured at day 3. Live (green) Dead (red) and nuclear (DAPI blue)*

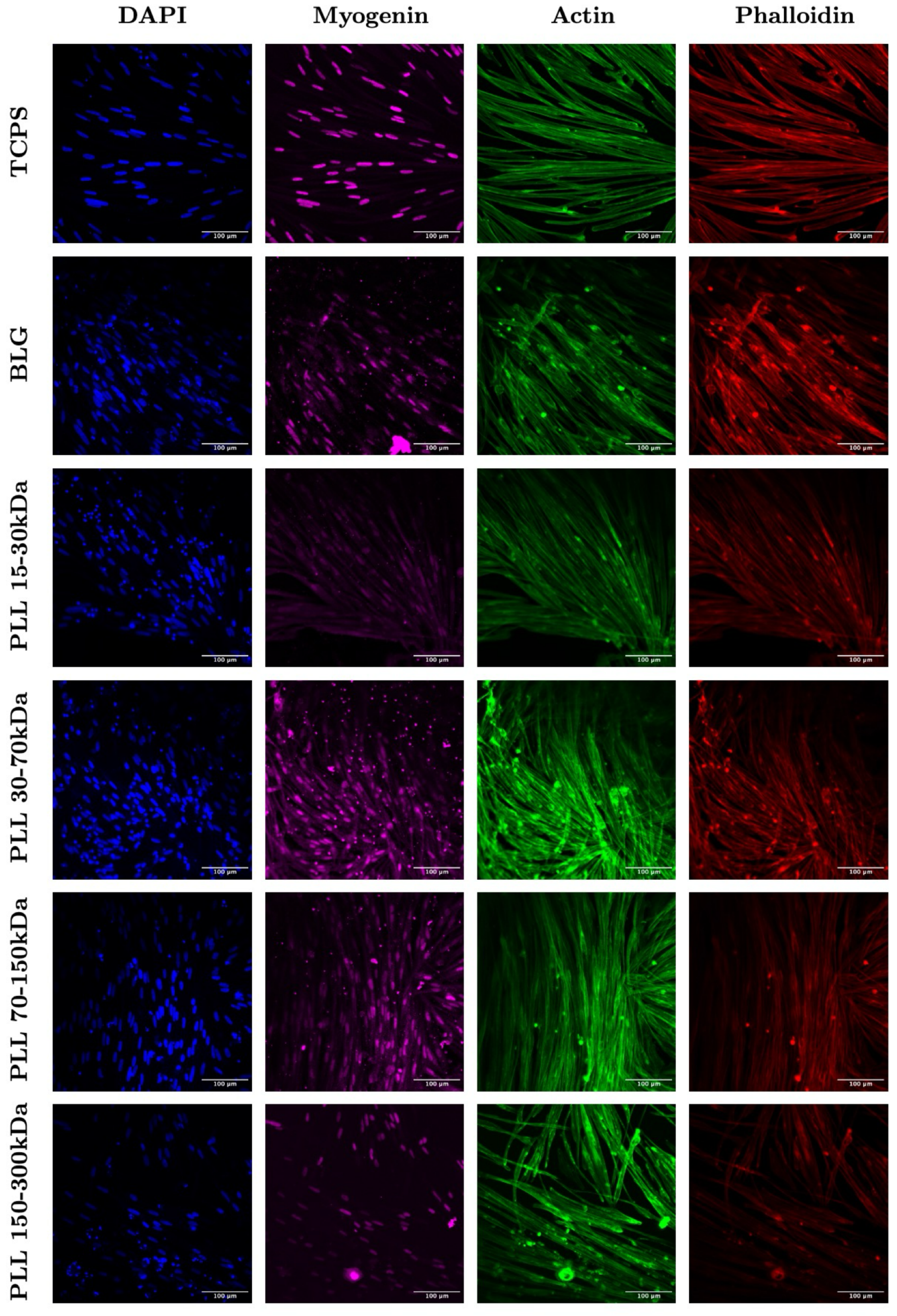

***Supplementary Figure S4.*** *Staining panel of programmed skeletal myocytes on pinned droplets functionalised with various protein nanosheets, coated with Geltrex, at day 5. Individual channels from Figure 2 are shown separately.*

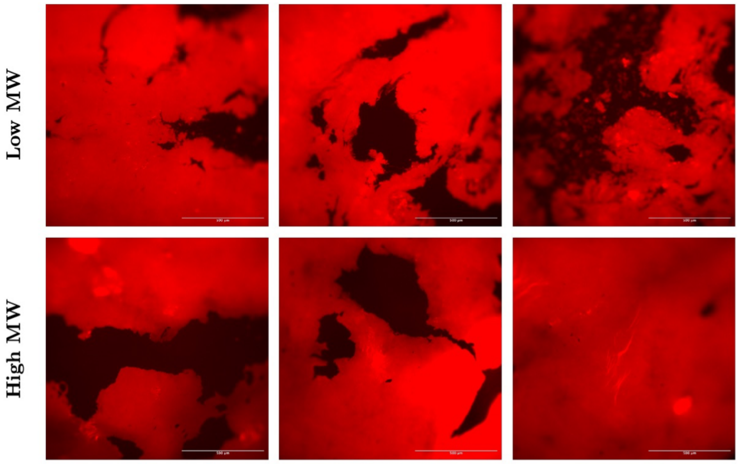

***Supplementary Figure S5.*** *PLL interface integrity – three repeats showing the range of fracture patterns*

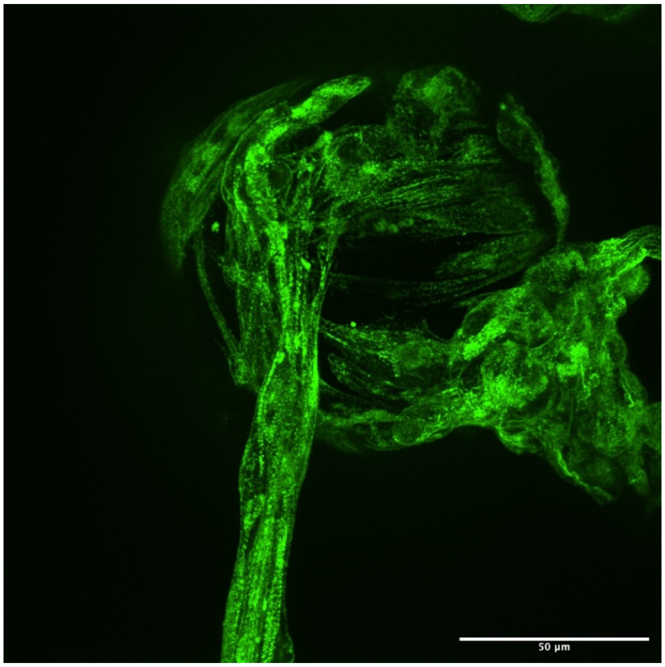

***Supplementary Figure S6.*** *Magnified view of programmed skeletal myocytes on microdroplet*

***Supplementary Table S1.*** *Composition of basal skeletal muscle medium.*

| Basal skeletal muscle medium | |
| --- | --- |
| Reagent/Media | Per 100ml |
| DMEM - High glucose | 98ml |
| Glutamax (100X) | 1ml |
| ITS-G (100X) | 1ml |

***Supplementary Table S2.*** *Composition of complete skeletal muscle medium.*

| Complete skeletal muscle medium | |
| --- | --- |
| Reagent/Media | Per 50ml |
| Basal skeletal muscle medium | 44.5ml |
| KnockOut Serum Replacement (KOSR) | 5ml |
| N2 Supplement (100X) | 500ul |

***Supplementary Table S3.*** *Composition of Doxycycline and ROCKi supplemented complete skeletal muscle medium.*

| Supplemented complete skeletal muscle medium | |
| --- | --- |
| Reagent/Media | Per 10ml |
| Complete skeletal muscle medium | 10ml |
| ROCKi (final conc. 10µM) | 10ul |
| Doxycycline (final conc. 1µg/mL) | 5ul |

***Supplementary Table S4.*** *Composition of basal glutamatergic neuron medium.*

| Basal glutamatergic neuron medium | |
| --- | --- |
| Reagent/Media | Per 100ml |
| Neurobasal | 99ml |
| Glutamax (100X) | 1ml |
| 2-Mercaptoethanol (final conc. 25µM) | 50ul |

***Supplementary Table S5.*** *Compositions of complete neuron media, including doxycycline and supplement compositions.*

| | |
| --- | --- |
| Complete glutamatergic neuron medium | |
| Reagent/Media | Per 100ml |
| Basal glutamatergic neuronal medium | 50ml |
| B27 (50X) | 1ml |
| NT3 (final conc. 10ng/mL) | 10ul |
| BDNF (final conc. 5ng/mL) | 25ul |
| Complete glutamatergic neuron medium supplemented with Doxycycline | |
| Reagent/Media | Per 10ml |
| Complete glutamatergic neuron medium | 10ml |
| Doxycycline (final conc. 1µg/mL) | 5ul |
| Complete glutamatergic neuron medium supplemented with Doxycycline and DAPT | |
| Reagent/Media | Per 10ml |
| Complete glutamatergic neuron medium | 10ml |
| Doxycycline (final conc. 1µg/mL) | 5ul |
| DAPT (final conc. 10µM) | 5ul |
